# Auditory neurofeedback enables bidirectional comodulation of two cortical rhythms in freely-moving mice

**DOI:** 10.64898/2026.12.08.772451

**Authors:** Sai Kit Choi, Liang Chen, Jianguang Ni

**Affiliations:** State Key Laboratory of Brain Function and Disorders and MOE Frontiers Center for Brain Science, and the Institutes of Brain Science, Fudan University, Shanghai, 200032, China; School of Basic Medical Sciences, Shanghai Pudong Hospital, Fudan University Pudong Medical Center, Fudan University, Shanghai 200032, China; Department of Neurosurgery, Huashan Hospital, State Key Laboratory of Brain Function and Disorders, MOE Frontiers Center for Brain Science, and the Institutes of Brain Science, Fudan University, Shanghai, 200032, China

**Keywords:** neurofeedback, local field potential, neural oscillation, operant conditioning, comodulation

## Abstract

**Objective:** Regulation of rhythmic cortical neural oscillations (CNOs) is often subject to intricate interactions between frequency bands. While neurofeedback (NFB) enables endogenous modulation of neural activity, differential targeting of CNOs at multiple narrow frequencies remains challenging. We developed a local field potential-based neurofeedback paradigm in mice to modulate dual frequencies of CNOs.

**Approach:** An auditory-based NFB system trained mice to modulate normalized gamma power (NGP) recorded from the primary motor cortex (M1) via operant conditioning. NGP was mapped onto five tone frequencies, with adaptive thresholds to enhance task performance.

**Main results:** NFB-trained mice progressively reached higher thresholds across sessions. During target-hit trials, NFB-trained mice showed significantly enhanced gamma power (30–43 Hz) and suppressed beta power (13–30 Hz) in M1. Although baseline power did not show changes across sessions, we observed substantially increased gamma modulation preceding hit in NFB-trained mice. General linear model analyses yielded opposite directions of association between target-hit probability and power: positive in the gamma band and negative in the beta band. Functional connectivity analysis indicates that NFB training did not alter phase synchronization between M1 and dorsolateral striatum.

**Significance:** These findings demonstrate the feasibility of auditory NFB-induced bidirectional comodulation of cortical gamma and beta rhythms in freely moving mice, paving the way for more precise regulation of brain activity with neurofeedback training.

## 1. Introduction

Research has demonstrated that individuals can learn to regulate patterns of their brain activity through neurofeedback training (Shanechi, 2019; Sitaram et al., 2017). Neurofeedback involves online measuring ongoing neural activity and transforming it into a sensory feedback signal, allowing individuals to monitor and modulate targeted neural activity in real time (Enriquez-Geppert et al., 2017; Fetz, 2007; Papo, 2019; Sitaram et al., 2017). This approach has been extensively investigated in humans (Pfeiffer et al., 2024; Thibault et al., 2018; Viviani & Vallesi, 2021) and animals (Engelhard et al., 2013; Koralek et al., 2012), particularly for conditioning cortical neural oscillations (CNOs). Previous studies have demonstrated that non-human primates can learn to modulate oscillatory power measured from local field potentials (LFPs) in the primary motor cortex (M1) and primary visual cortex (V1) through visual feedback and operant conditioning (Chauvière & Singer, 2019; Engelhard et al., 2013; Khanna & Carmena, 2017). Similarly, mice can be trained to increase low-gamma power in M1 or V1 through auditory feedback (Shi et al., 2024). These findings have established the feasibility of LFP neurofeedback for investigating the capacity for volitional modulation of cortical oscillations.

CNOs reflect the coordinated activity of neural populations and have been implicated in a range of cognitive and sensorimotor functions (Buzsáki et al., 2012; Buzsáki & Draguhn, 2004; Donner & Siegel, 2011; Einevoll et al., 2013). Rhythmicity, dominant frequency and power distribution of the CNOs constrained the pattern of neural information processing. Apart from broadband spectral components, narrow frequency bands have been associated with distinct, albeit potentially complementary, functional roles. Beta oscillations have been associated with preparatory or anticipatory processes, sensorimotor maintenance, and top-down control (Barone & Rossiter, 2021; Engel & Fries, 2010; Lundqvist et al., 2024; Schmidt et al., 2019; Spitzer & Haegens, 2017), whereas gamma oscillations contribute to local computation, selective information coding, and neuronal communication (Bosman et al., 2014; Fernandez-Ruiz et al., 2023; Fries, 2009). Moreover, oscillatory activity across low- and high-frequency bands can exhibit dynamic interactions, such as phase-amplitude, phase-phase, and amplitude-amplitude couplings (Canolty & Knight, 2010; Helfrich et al., 2016; Hipp et al., 2012; Hyafil et al., 2015). For instance, interactions involving gamma and beta activity have been implicated in working memory (Lundqvist et al., 2016; Lundqvist et al., 2018; Omelyusik et al., 2026), motor control (Guerra et al., 2022; Jiang et al., 2024; Zhao et al., 2025), and information propagation and integration across cortical networks (Bastos et al., 2015; Michalareas et al., 2016; Richter et al., 2017). Therefore, establishing methods to comodulate multiple narrow frequency bands will provide powerful tools for precise neuromodulation and causal mechanism dissection.

Previous research on LFP neurofeedback predominantly targeted individual frequency bands (Chauvière & Singer, 2019; Engelhard et al., 2013; Khanna & Carmena, 2017; Shi et al., 2024). In this study, we developed a real-time LFP neurofeedback training paradigm targeting both cortical gamma and beta oscillations in freely moving mice. Our protocol incorporated several methodological modifications comparing to previous studies (Shi et al., 2024; Lu et al., 2025). First, we adopted normalized gamma power (NGP) as the reinforcer metric, defined as the power ratio between the low-gamma band (30–43 Hz) and a broader range (13–43 Hz) encompassing both beta and low-gamma bands. Unlike absolute gamma power, NGP captures the relative contribution of gamma activity compared with beta activity, allowing for successful modulation through increased gamma power, decreased beta power, or a combination of both. Second, we implemented an adaptive threshold that increased (decreased) following successive target hits (failures). This procedure was intended to accommodate fluctuations in performance while progressively adjusting task difficulty during training (Bauer et al., 2016; Dhindsa et al., 2018; see also Jacques et al., 2026). Third, to help distinguish selective changes associated with NGP training from non-specific effects of contextual factors (Maaz et al., 2026; Ros et al., 2020), we incorporated an active sham control condition in which reinforcement was contingent on a randomly selected control metric rather than NGP.

We trained mice to modulate LFP power in M1 and examined whether NGP conditioning was associated with distinct patterns of gamma and beta modulation during target-hit trials compared with the control condition. Given the relative nature of NGP, we hypothesized that successful modulation would be characterized by increased gamma power and/or decreased beta power. Further, potential changes in oscillatory dynamics across training sessions and related group differences were investigated. Finally, we explored whether functional connectivity between M1 and dorsolateral striatum (DLS) might change during training. Altogether, this study establishes an experimental framework for studying volitional comodulation of two neural oscillations in interconnected brain regions, which may facilitate future mechanistic investigations of neurofeedback learning.

## 2. Materials and methods

### 2.1 Animal preparation

Twelve male C57BL/6JGpt mice (GemPharmatech, Nanjing, China), aged 10–11 weeks, were used in this study. For tetrode implantation, mice (23–28 g) were initially anaesthetized with 4% isoflurane and maintained under anesthesia at 1.5% isoflurane during surgery. Each mouse was secured in a stereotaxic frame, and tetrode arrays were unilaterally implanted in M1 and DLS. Stereotaxic coordinates relative to bregma were used to position the tetrode arrays (M1: AP = 1.54 mm, ML = −1.50 mm, DV = −1.00 mm; DLS: AP = 0.26 mm, ML = −2.50 mm, DV = −3.00 mm). The implant was secured using cranial screws (M0.8 ×2mm, Evermountain Tech, Shanghai, China) and dental cement. One screw position over the right occipital bone was connected to the ground electrode.

Following surgery, mice were placed on a heating pad to facilitate recovery and subsequently housed individually with unlimited access to food and water under a 12-h light/dark cycle. During the post-operative period, animal health and body weight were monitored. At 2–3 days before training (6–7 days after surgery), mice were handled and habituated to the operant chamber, with tones presented randomly to familiarize them with the auditory stimuli. Water restriction was implemented 24 h before training. The mice were randomly assigned in a 1:1 ratio to either the neurofeedback training group (NFB; N = 6) or the active sham control group (CTR; N = 6). Online feedback for both groups was contingent on conditioned channels in M1. Since access to water was limited during the training period, body weight was monitored across sessions, and no mice exhibited losses exceeding 16% of pre-training weight.

### 2.2. Electrophysiology

Extracellular LFPs were recorded using an Open Ephys Acquisition Board (Open Ephys Production Site, Lisbon, Portugal) connected to a custom-built 32-channel tetrode array. The array comprised eight tetrodes, each consisting of four polyamide-coated nickel–chrome wires (0.127 mm in diameter, Alleima, Sandviken, Sweden). The wires were connected to an electrode interface board (EIB; Omnetics, Minneapolis, Minnesota, USA) and secured by gold pins (Open Ephys Production Site, Lisbon, Portugal). Before implantation, the tetrode tips were gold-electroplated using a non-cyanide gold solution (SIFCO Applied Surface Concepts, Independence, Ohio, USA), until the electrode impedance fell below 250 kΩ, as measured using the nanoZ toolkit (Plexon Inc., Dallas, Texas, USA). <u>A separate Teflon wire (34 AWG, CnC Tech LLC, Chandler, Arizona, USA)</u> <u>was connected to the EIB and secured to a screw implanted in the occipital bone to provide</u> <u>electrical grounding.</u>

Data acquisition was conducted using Open Ephys GUI v0.6.5 (Siegle et al., 2017), with pre-selected plugins configured for recording and online feedback. The plugins were arranged in the following order: OE FPGA Acquisition Board → Record Node → Common Average Reference (CAR) → ZMQ Interface → LFP Viewer. The Acquisition Board was configured with a sampling rate of 10 kHz and a bandwidth of 0.2–8850 Hz. The Record Node stored the continuous multi-channel data in binary format at a designated address. The CAR performed online re-referencing by subtracting the average signal across the reference channels from the affected channel signals. The ZMQ Interface streamed data buffers from the selected (re-referenced) channels to the Python-based BMI for real-time processing. Finally, the LFP viewer displayed the channel signals for online monitoring. The official latency of the Open Ephys system was 21 ms.

### 2.3. Brain-machine interface

Figure 1a provides an overview of the neurofeedback system. The BMI for online feedback was implemented using a customized program written in Python 3.9.19 and executed in Visual Studio Code v1.107.1. Auditory feedback was delivered through five discrete pure tones with frequencies of 2.83, 4.00, 5.66, 8.00, and 11.31 kHz. The highest-frequency tone (11.31 kHz) represented the target associated with rewards. These frequencies were selected for wider pitch intervals than those used in previous research (Shi et al., 2024), with the intention to enhance perceptual discriminability of the feedback signals (Han et al., 2007).

**Figure 1.**
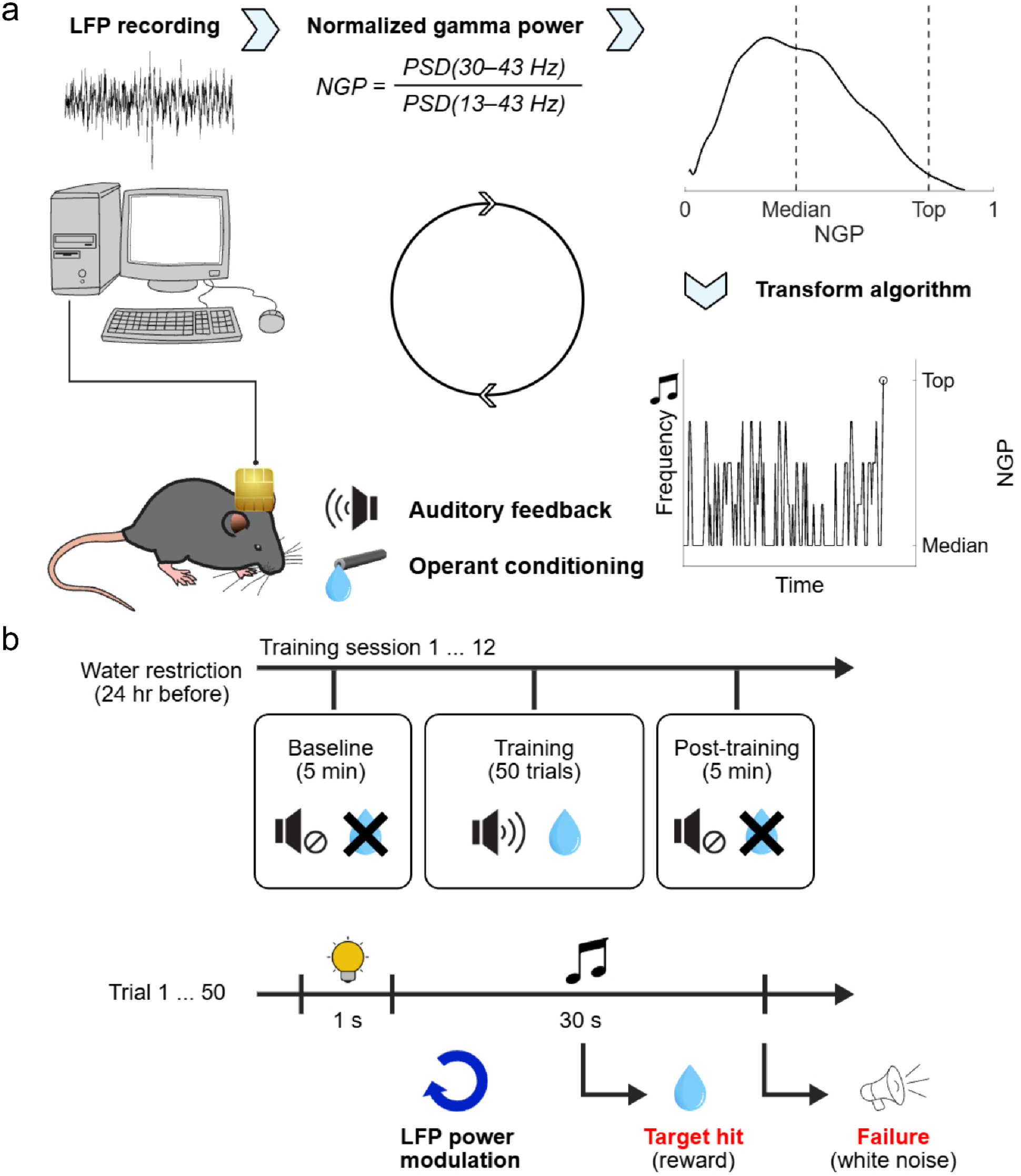
Neurofeedback training protocol. (a) Schematic of the neurofeedback paradigm. M1 LFP signals were streamed from the Open Ephys system to a Python-based BMI to calculate the current NGP, which was mapped onto discrete tone frequencies (higher pitches indicating closer proximity to the target). Mice were trained to upregulate NGP through operant conditioning. (b) Experimental blocks and trial structure. During the baseline and post-training blocks, no auditory feedback or reward was provided. The baseline NGP distribution was used to initialize the median and top (99% quantile) power thresholds (note that the CTR group had a different control metric). During the training block, mice had 30 s to modulate NGP and received a water reward upon reaching the target. Trials without a target hit within the time limit were classified as failures and followed by a white-noise burst.

Before initiating the BMI, channels exhibiting excessive noise or artifacts were excluded from common average reference (CAR) based on visual inspection. Four LFP channels in M1 were then selected in the ZMQ Interface for streaming. After the recording was started in Open Ephys, the Python program was launched with the experimental condition specified (i.e., neurofeedback or active sham control). The program primarily used the *pyzmq*, *NumPy*, and *SciPy* libraries for data acquisition and signal processing. The online LFP transform algorithm performed spectral estimation using a 500-ms sliding window in 100-ms time steps. The processing pipeline consisted of the following procedures:

a. Data access and buffering. Incoming data packets from the ZMQ Interface were assigned to separate buffers for the four selected channels. Specifically, the ZMQ Interface streamed channel-specific data packets sequentially, with approximately 192 samples per packet at the sampling rate of 10 kHz. Data from each channel were accumulated in loops until sufficient samples were available for a 500-ms window. Subsequent computations were subsumed under the data-access loops and were performed using temporally corresponding data buffers from the four channels.
b. Data preprocessing and spectral estimation. Once enough data had accumulated, the BMI extracted the 500-ms window from each channel and applied the preprocessing procedures: re-sampling to 1 kHz (with built-in anti-aliasing filtering), fourth-order Butterworth bandpass filtering at 1–100 Hz, and Hanning windowing. PSD was estimated using FFT, and the spectral estimates were then averaged across the channels to obtain power for a narrow band and a broader band. In the NFB condition, the control metric was defined as normalized gamma power (NGP):

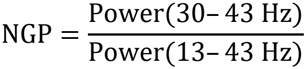 In the CTR condition, the control metric was defined as randomized normalized power (RNP):

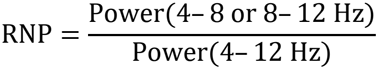

RNP was randomly selected at the start of each session internally by the BMI and could vary from session to session. After obtaining the power value for the current window, the earliest 100-ms data were discarded from each channel buffer. The remaining data were retained and merged with incoming new samples until the next 500-ms window was available, allowing the control metric to be updated approximately every 100 ms.
c. Baseline estimation. Each session began with a 5-min baseline block during which the control metric was continuously computed and stored without auditory feedback or reward delivery. At the end of the period, the median (M) and top (T; 99% quantile) power of the baseline distribution were determined. These values served as the initial reference for mapping ongoing neural activity onto auditory feedback and for defining the reinforcement threshold.
d. Auditory feedback generation. During training, the current value of the control metric was mapped onto one of five discrete tone frequencies according to the following expression:

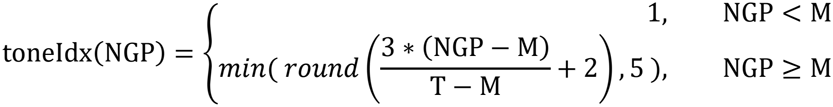 In this equation, M represents the baseline-derived median, T represents the initial threshold, and toneIdx denotes the resulting pure tone (1–5), where 1 refers to the lowest tone (2.83 kHz), and 5 refers to the highest tone (11.31 kHz). Hence, higher NGP values were mapped onto higher-frequency tones. This mapping was adapted from Shi et al. (2024), in which mean gamma power was transformed into 15 possible tone gradients. To minimize contamination from high-amplitude artifacts, the program simultaneously monitored the peak-to-peak voltage fluctuations in each conditioned channel. An LFP threshold was established from the distribution of peak-to-peak amplitudes measured during baseline and capped at 1,000 μV. If any conditioned channel exceeded the threshold within the current 500-ms window, toneIdx was automatically set to the lowest, preventing the current control metric from achieving target attainment. Auditory stimuli were generated using the *sounddevice* Python library and presented through a USB-connected speaker. Each tone lasted a nominal duration of 100 ms, and sound intensity was approximately 65 dB.
e. Target detection and reinforcement. The BMI continuously monitored toneIdx during each trial. A target hit was registered when the target tone (toneIdx = 5) was maintained in two consecutive time bins (∼200 ms). Upon target detection, the program would trigger a transistor–transistor logic (TTL) signal to the Bpod system to deliver water reward. The target tone would hold on for an additional 1 s to promote learning. If no target attainment was detected within 30 s of trial initiation, the trial was registered as a failure. In this case, the BMI would trigger Bpod to generate a white-noise burst for 1 s. Regardless of trial outcomes, the next trial would only begin when the control metric returned to the baseline median level. Otherwise, no auditory feedback was provided.
f. Adaptive thresholding. To accommodate real-time changes in task performance and encourage greater modulation of the control metric, the auditory feedback mapping was adjusted dynamically according to recent trial outcomes. Following five consecutive target hits (10% of a session), both the reference median (M) and threshold (T) were increased by 0.05. The updated mapping was then applied to subsequent trials, and the counter was reset.

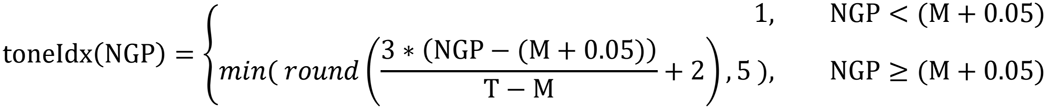 To preserve the room for upregulation, the increased reference median and threshold were capped at 0.8 and 1.0, respectively. Conversely, following eight consecutive failures (∼16% of a session), the threshold was decreased by 0.05, while the reference median remained unchanged. This design was intended to reduce task difficulty while preserving the baseline level of activity.

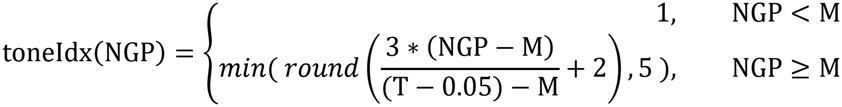

Despite the adjustment, the threshold was constrained to remain at least 0.1 above the reference median throughout training.

### 2.4. Behavioral task

There were 12 training sessions (S1–S12) in total. Each session consisted of three blocks: 5-min baseline, neurofeedback training, and post-training blocks (figure 1b). No auditory feedback or reward was provided during the baseline and post-training blocks, and the subject was not required to make any responses. The training block included 50 trials. During training, each trial began with a 1-s LED cue, signaling readiness for trial initiation. Meanwhile, the trial (with auditory feedback) was initiated only when the current control metric returned to or fell below the reference level (see Section 2.3). Following the onset of the auditory cursor, the subject had up to 30 s to reach the target tone by modulating the control metric. If a target hit was registered within the time limit, a 10-μL water reward was delivered, allowing the subject to drink for 3 s, followed by a 2-s intertrial interval (ITI). If no hit was detected within the time limit, a 1-s white-noise burst was presented, followed by the ITI. The training block terminated automatically after 50 trials. Throughout training, the reinforcement threshold was dynamically adjusted according to task performance to maintain moderate task difficulty and encourage progressively greater modulation of targeted activity (see Section 2.3).

### 2.5. Behavioral apparatus

The behavioral apparatus was controlled by a Bpod State Machine r2+ (Sanworks LLC, Rochester, New York, USA), which operated on a computer separate from that used for Open Ephys recording and the Python-based BMI. The Bpod system controlled the LED cue, water reward delivery, and white-noise bursts. Mouse behavior ports and corresponding port interface boards (PIBs) were custom-assembled according to the instructions provided by Sanworks (accessed from https://sanworks.github.io/Bpod_Wiki/assembly/mouse-behavior-port-assembly/). A solenoid valve (Sanworks LLC, Rochester, New York, USA) mounted on one PIB regulated water delivery from a reservoir to a stainless-steel drinking tube accessible to the mouse. The PIBs were connected to the Bpod State Machine using CAT6 cables. A Bpod HiFi Module HD (Sanworks LLC, Rochester, New York, USA), also connected via CAT6, generated the 1-s white noise following unsuccessful trials. Behavioral sessions were controlled using a customized MATLAB R2023a (The MathWorks, Inc., Natick, Massachusetts, USA) script executed through the Bpod interface (see documentation at https://sanworks.github.io/Bpod_Wiki/user-guide/protocol-development/).

Communication between the Bpod system and the BMI was established using a multi-function input/output (I/O) device (MCC USB-1208FS-Plus, Measurement Computing Corporation, Norton, Massachusetts, USA). The hardware wiring was illustrated in figure 2. The MCC device was connected via USB to the computer running Open Ephys and the BMI and was controlled using the *mcculw* Python library. Digital I/O channels provided three communication pathways between the systems:

a. Trial-enable signal. A BNC output from the Bpod State Machine was connected to a digital input on the MCC device. For each trial, Bpod activated this pathway to signal that the trial was ready to proceed and that the BMI could start auditory feedback and target detection procedures once NGP returned to the reference level. This signal remained active until trial termination.
b. Target-hit signal. A digital output from the MCC device was connected to a BNC input on the Bpod State Machine. When the BMI detected a hit, it transmitted a trigger to Bpod to initiate water delivery and terminate the trial. The Bpod trial-enable signal was then deactivated, preventing target detection until the next trial.
c. Trial-failure signal. A second digital output from the MCC device was connected to another BNC input on the Bpod State Machine. If the BMI did not detect a hit within a 30-s response period, it transmitted a trigger to Bpod to signal failure. This signal initiated a 1-s white-noise burst and terminated the trial, deactivating the trial-enable signal.

**Figure 2.**
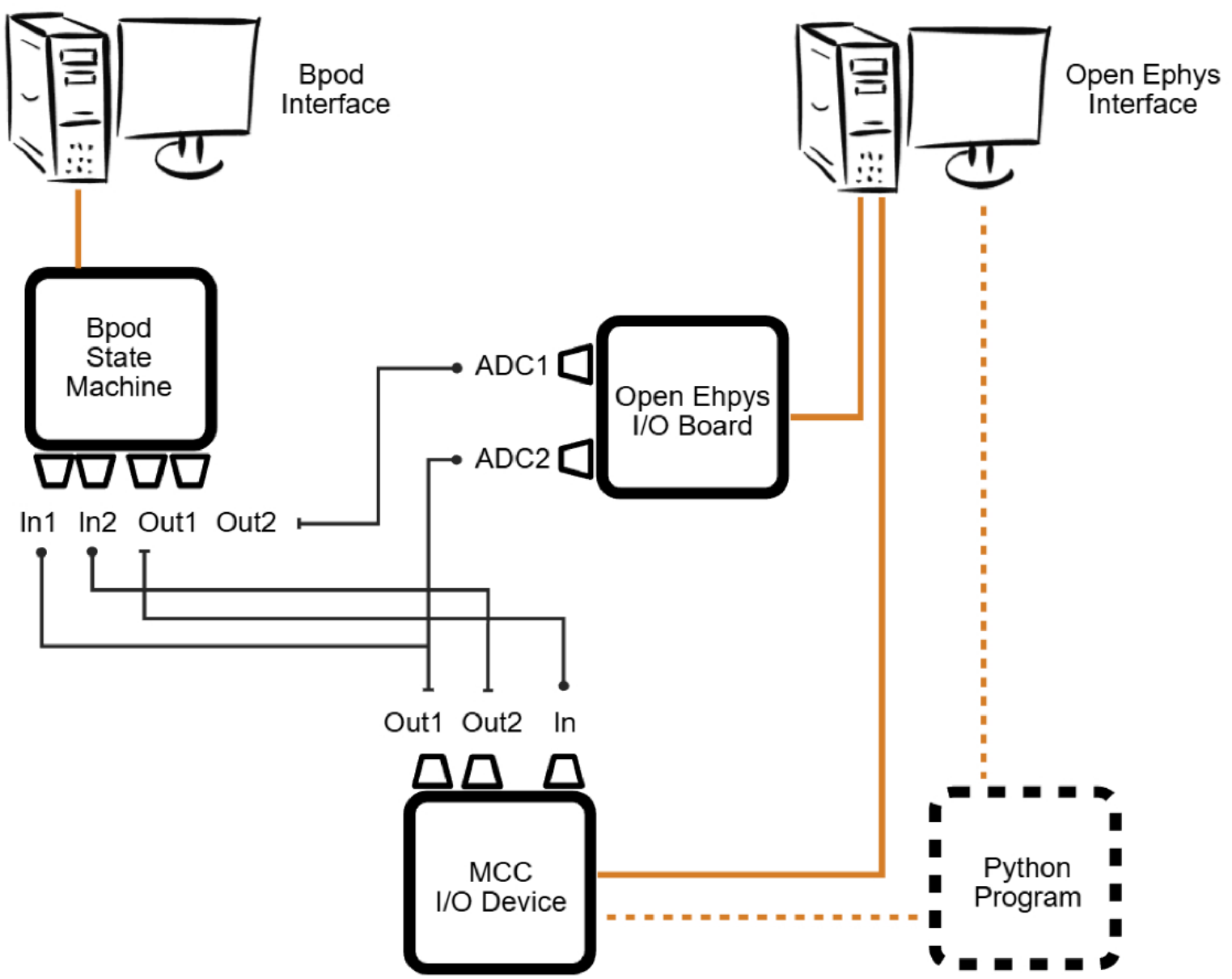
Hardware connections and signal routing. Schematic of connections among the hardware systems. The pathway from Bpod (Out1) to the BMI program through MCC (In) provides the trial-enable signal, indicating readiness to proceed. In parallel, Bpod (Out2) sends a signal to Open Ephys (ADC1) to mark the trial-on state. Upon a target hit, the program sends a signal through MCC (Out1) to Bpod (In1) to trigger reward delivery and trial termination, while simultaneously sending a pulse to Open Ephys (ADC2) to mark the target-hit event. Upon trial failure, the program sends a signal through MCC (Out2) to Bpod (In2) to trigger a white-noise burst and trial termination.

The behavioral task was conducted in a custom-made acrylic operant chamber (25 ×25 × 32 cm) comprising two compartments. The upper compartment accommodated a freely moving mouse and contained two behavior ports (∼1 cm apart) positioned with the center approximately 1.7 cm above the grating floor. The lower compartment served as a waste collection tray. Water rewards were consistently delivered through the port located on the right, with the mouse facing the ports; meanwhile, LED cues were presented at the port on the left. The operant chamber and speakers were placed within a sound-attenuating enclosure during experiments. The chamber was cleaned with 75% ethanol after each training session.

### 2.6. Data analysis

#### 2.6.1. Behavioral performance

The primary behavioral metrics in this study included rewards per minute (RPM) and maximal improvement. RPM was defined as the total number of rewards obtained (i.e., target hits) divided by the duration of the training block in minutes. This metric provided an index of the overall task performance within each session, integrating both the hit rate and trial duration. Meanwhile, maximal improvement was defined as the difference between the highest threshold attained during a session and the baseline median power. This measure quantified the progression of task performance relative to the initial baseline within each session. To further examine the potential learning in NFB mice, we analyzed the NGP threshold in every successful trial across sessions.

#### 2.6.2. Spectral analysis

Offline spectral analyses were performed using customized MATLAB scripts and the FieldTrip toolbox (Oostenveld et al., 2011). Continuous LFP signals were down-sampled to 1 kHz, bandpass-filtered (two-way fourth-order Butterworth filter) between 2 and 120 Hz, and notch-filtered at 50 and 100 Hz to attenuate line-noise contamination. The preprocessed signals were segmented into epochs corresponding to the baseline (5 min), target-hit trials (500 ms before hit), and post-training (5 min) periods. PSD was estimated for each epoch using the multi-taper FFT method over a frequency range of 2–120 Hz. For analysis of power across experimental blocks, PSD was normalized by the sum of frequencies, and mean power values were then computed for the gamma (30–43 Hz) and beta (13–30 Hz) bands. To characterize the temporal evolution of oscillatory activity surrounding target hits, time-frequency representations (TFRs) of power were computed using the multi-taper convolution method over a frequency range of 2–60 Hz (window = 1 s before and after hit, time step = 50 ms). TFR power was baseline-normalized by dividing trial-level power by the respective time-averaged baseline power at each frequency and converted into decibel (dB) units. The baseline-normalized TFRs were then analyzed to quantify changes in gamma and beta activity before hit.

#### 2.6.3. Modulation depth

Modulation depth was calculated to quantify the magnitude of gamma (30–43 Hz) and beta (13–30 Hz) power fluctuations in the pre-hit interval when peak NGP modulation took place (approximately from −500 to −300 ms). For each trial, power values in the window 2 s before and after hit were z-score normalized for each frequency band based on the mean and standard deviation across that interval. Modulation depth was defined as the mean z-scored power in the pre-hit window.

#### 2.6.4. Single trial analysis

To quantify trial-level oscillatory activity, each trial was first divided into non-overlapping 500-ms segments. Gamma (30–43 Hz) and beta (13–30 Hz) power were estimated for each segment and then averaged to obtain mean trial power for each frequency band. Furthermore, the mean trial power was log-transformed and corrected for the session-specific log-transformed baseline power by subtraction. This metric was subsequently used to predict trial outcomes in statistical models.

#### 2.6.5. M1–DLS functional connectivity

Analyses of the functional connectivity between M1 and DLS during target-hit trials were conducted using the debiased weighted phase lag index (dwPLI) and phase slope index (PSI). The dwPLI was used to characterize the consistency of non-zero-lag phase relationships between LFP signals across the regions, while reducing sensitivity to spurious synchronization arising from volume conduction (Vinck et al., 2011). Meanwhile, PSI was used to quantify frequency-dependent phase differences that may provide information about the directionality of inter-regional interactions (Nolte et al., 2008). Connectivity analyses were performed on epochs from target-hit trials (500 ms before hit) using FieldTrip (with the Hanning-windowed FFT method). Frequency-resolved dwPLI and PSI were estimated across trials within each session over a frequency range of 2–45 Hz. The resulting connectivity estimates were first averaged across M1–DLS channel pairs and then computed across the gamma (30–43 Hz) and beta (13–30 Hz) bands. A positive sign of PSI suggests a phase lead from DLS to M1, whereas a negative sign suggests a phase lead from M1 to DLS.

#### 2.6.6. Statistical analysis

Statistical analyses were performed in MATLAB using linear mixed-effects models (LMMs) and generalized linear mixed-effects models (GLMMs). LMMs were fitted using the *fitlme()* function with restricted maximum likelihood estimation to examine group differences and training-related changes in behavioral performance, spectral power, modulation depth, and functional connectivity. Model specifications were as follows:

##### Behavioral

RPM ∼ Session + (1|Subject)

Maximal improvement ∼ Session + (1|Subject)

NGP threshold ∼ Session + (1|Subject) + (1|SubjectSession)

##### PSD

Target-hit trials: Gamma/Beta Power ∼ Group + (1|Subject) + (1|SubjectSession) Baseline and Post-training: Gamma/Beta Power ∼ Group + (1|Subject)

##### TFR

Gamma/Beta Power ∼ Group + (1|Subject) + (1|SubjectSession)

##### Gamma–Beta TFR association

Beta Power ∼ Gamma Power*Group + (1|Subject) + (1|SubjectSession)

##### Modulation depth

Modulation depth ∼ Group + (1|Subject) + (1|SubjectSession)

##### Training-related changes

Baseline: Gamma/Beta Log Power ∼ Group*Session + (1|Subject)

Target-hit trials: Gamma/Beta TFR Power ∼ Group*Session + (1|Subject) + (1|SubjectSession)

##### Functional connectivity

Gamma/Beta dwPLI ∼ Group*Session + (1|Subject) Gamma/Beta PSI ∼ Group*Session + (1|Subject)

To examine the association between oscillatory activity and trial outcomes, a binomial GLMM with a logit link function was fitted using the *fitglme()* function with the Laplace approximation. The dependent variable “Hit” was binary (1 = target hit; 0 = failure). Gamma and beta predictors were obtained from the calculation of mean trial power described above. The model specification was as follows:

Hit ~ Group*Gamma Power*Session + Group*Beta Power*Session + (1|Subject) + (1|SubjectSession)

Session was treated as a continuous predictor and centered at S1 in all models involving session-related effects. Multiple comparisons of PSD across experiment blocks were controlled using Holm correction. Statistical significance was determined at an alpha level of 0.05. Model fit was characterized using the adjusted R^2^ value reported by MATLAB’s *fitlme()* function, which provides a measure of model fit that accounts for the number of fixed-effect coefficients relative to the number of observations.

To characterize group differences across sessions, session-averaged effects were estimated for the GLMM and LMM (dwPLI and PSI) analyses. For the GLMM, population-level predicted hit probabilities were computed at each observed session using the fixed-effects component, with subject-specific random effects excluded. For visualization of the association between hit probability and gamma/beta power, the non-plotted frequency-band predictor was held at its overall median, while the plotted predictor was varied over a common range defined by the intersection of the 5th–95th percentile ranges of the two groups. Predicted probabilities were then averaged across sessions to obtain session-averaged prediction curves. Confidence intervals were calculated using the delta method based on the fixed-effect covariance matrix.

To quantify session-averaged associations between gamma/beta power and hit probability, as well as between-group differences in these associations, linear contrasts were constructed from the fixed-effect coefficients and evaluated at the mean-centered session. Specifically, group-specific Gamma and Beta effects were estimated for the NFB and CTR groups by combining the corresponding Gamma/Beta coefficients and their interactions with Group, Session, and both Group and Session. These contrasts estimated the associations between gamma/beta power and hit probability within each group, adjusted for the other frequency band. Between-group differences in these associations were estimated using contrasts combining the Group × Gamma/Beta and Group × Gamma/Beta × Session coefficients. Standard errors were calculated using the fixed-effect covariance matrix, and statistical significance was assessed using the *coefTest()* function.

For dwPLI and PSI, session-averaged group differences were estimated from the Group × Session interaction models using linear contrasts of the Group main effect and Group × Session interaction coefficient. Specifically, the estimated group difference was evaluated at the mean-centered session, corresponding to the arithmetic average of the model-estimated group differences across session levels. Standard errors and statistical significance were obtained similarly as described above.

## 3. Results

### 3.1. Task performance

Following system validation (supplementary information, figure S1), 12 mice were randomly assigned to either the NGP neurofeedback group (NFB; N = 6) or the active sham control group (CTR; N = 6). Both groups completed 12 training sessions (S1–S12). To evaluate task performance, we first examined the RPM across sessions (figure 3a). The NFB group generally obtained approximately 0.5–1.5 RPM, whereas the CTR group exhibited greater variability, ranging from approximately 1 to 5 RPM. Neither group showed a significant linear change in RPM across sessions (NFB: b = −0.006, SE = 0.006, t(70) = −0.98, p = 0.33; CTR: b = −0.076, SE = 0.056, t(70) = −1.36, p = 0.18).

**Figure 3.**
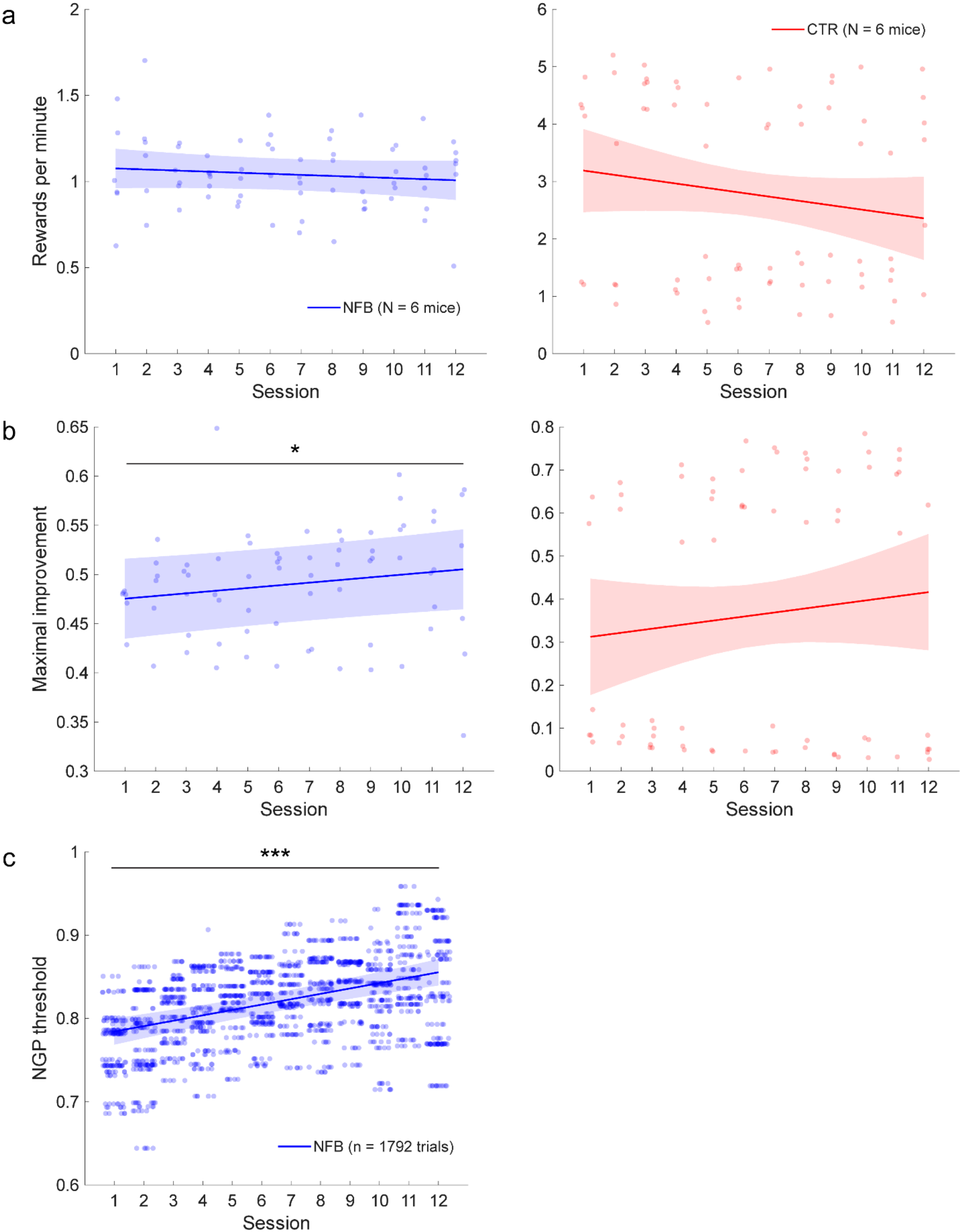
Behavioral performance during neurofeedback training. (a) RPM across sessions for the NFB (left) and CTR (right) groups. Session effects estimated using LMMs: NFB (b = −0.006, p = 0.33, adjusted R^2^ = 0.16); CTR (b = −0.076, p = 0.18, adjusted R^2^ = 0.01). (b) Maximal improvement (i.e., the highest threshold attained minus baseline median) across sessions for the NFB (left) and CTR (right) groups. Session effects estimated using LMMs: NFB (b = 0.003, p = 0.031, adjusted R^2^ = 0.59); CTR (b = 0.009, p = 0.37, adjusted R^2^ = 0.00). (c) NGP thresholds across sessions in the NFB group. Session effect estimated using an LMM: b = 0.006, p < 0.001, adjusted R^2^ = 0.56. Filled dots represent individual animals in (a–b) and individual trials in (c). Colored lines and shaded areas represent LMM-estimated means and 95% confidence intervals, respectively. *p < 0.05, **p < 0.01, ***p < 0.001.

We next examined maximal improvement in the control metric (i.e., NGP for NFB mice and RNP for CTR mice; figure 3b), defined as the difference between the highest threshold and the baseline median of a session. In NFB mice, maximal improvement significantly increased across sessions (b = 0.003, SE = 0.001, t(70) = 2.21, p = 0.031). In contrast, maximal improvement in CTR mice showed no significant linear change across sessions (b = 0.009, SE = 0.010, t(70) = 0.90, p = 0.37). Furthermore, in support of the learning of NGP modulation in NFB mice, we found a significant increase in the threshold attained for successful trials across sessions (b = 0.006, SE = 0.001, t(1790) = 6.32, p < 0.001; figure 3c).

These findings indicate that reward rates showed no noticeable changes across sessions in either group, whereas maximal NGP improvement increased over sessions in the NFB group. The observed patterns are consistent with the differences in the experimental contingency between groups. Specifically, NFB mice were conditioned to modulate NGP, while the threshold was dynamically adjusted according to task performance. As they attained successive target hits, the threshold increased accordingly, rendering further rewards progressively more difficult to obtain. Consequently, progressive improvements in task performance could occur without a coincident increase in reward rates. In contrast, CTR mice received reinforcement based on a randomly assigned control metric in each session rather than a consistent training target.

### 3.2. Task-dependent differential modulation in spectral power

To determine whether neurofeedback training was associated with selective modulation of the targeted oscillatory activity, we compared normalized PSD between the NFB and CTR groups across three experimental blocks: baseline, target-hit trials (500-ms epochs before hit), and post-training (figure 4). Because NGP reflects the relative contributions of gamma-band and beta-band activity, we analyzed the two frequency bands separately to characterize their respective modulation patterns.

**Figure 4.**
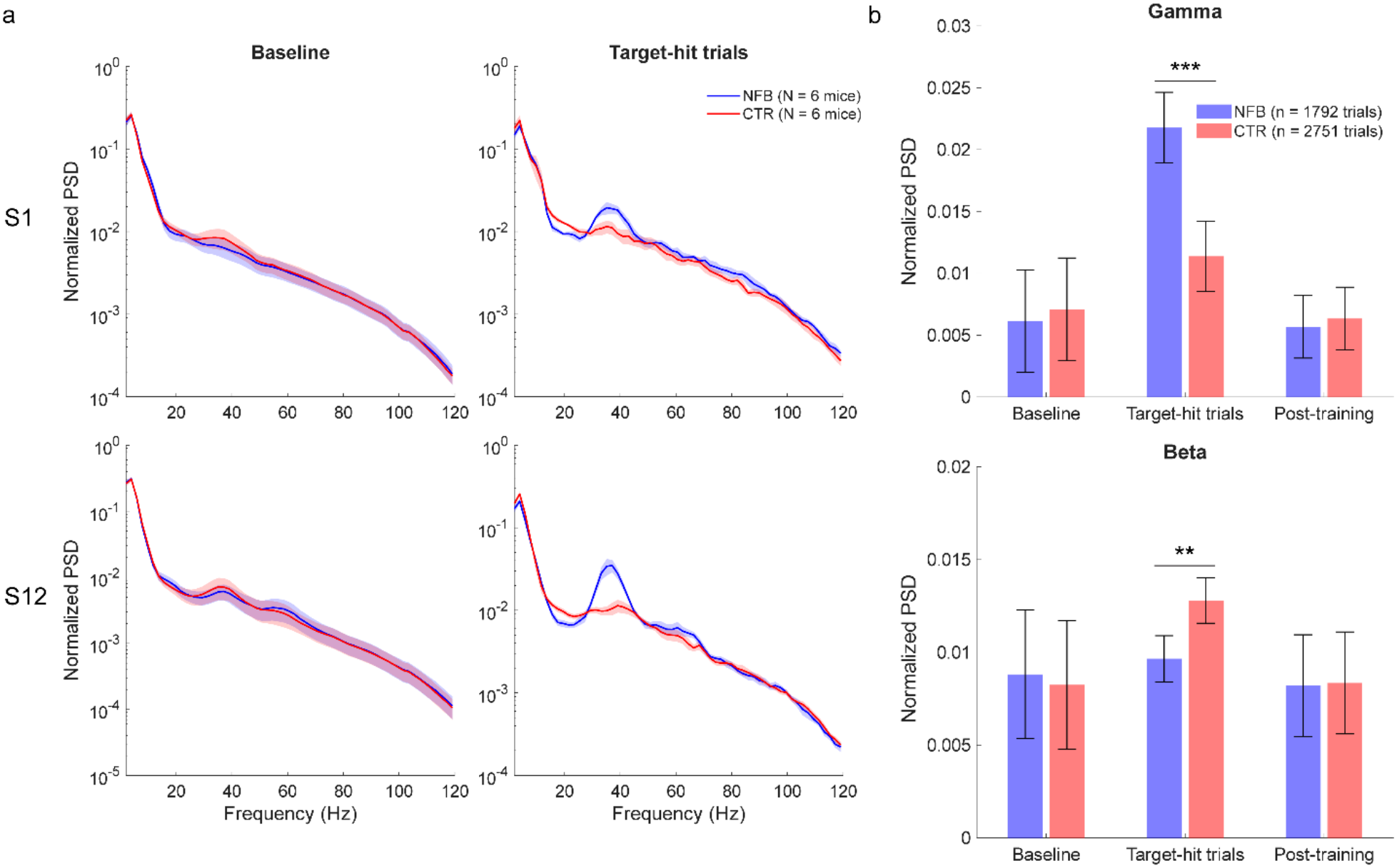
PSD across experimental blocks. (a) PSD for the NFB and CTR groups during the baseline (left) and target-hit trials (500 ms before hit; right) blocks in session 1 (S1; top) and session 12 (S12; bottom). Colored lines and shaded areas represent group means and standard errors of the mean, respectively. (b) Overall comparison of gamma (30–43 Hz; top) and beta (13–30 Hz; bottom) power between the NFB and CTR groups for the three blocks across all sessions. Group effects in gamma power estimated using LMMs: baseline (b = −0.001, Holm-adjusted p = 1.00, adjusted R^2^ = 0.91); target-hit trials (b = 0.010, Holm-adjusted p < 0.001, adjusted R^2^ = 0.40); post-training (b = −0.001, Holm-adjusted p = 1.00, adjusted R^2^ = 0.82). Group effects in beta power: baseline (b = 0.001, Holm-adjusted p = 1.00, adjusted R^2^ = 0.77); target-hit trials (b = −0.003, Holm-adjusted p = 0.001, adjusted R^2^ = 0.25); post-training (b = 0.000, Holm-adjusted p = 1.00, adjusted R^2^ = 0.67). Colored bars and error bars represent LMM-estimated means and 95% confidence intervals, respectively. *p < 0.05, **p < 0.01, ***p < 0.001.

During target-hit trials, mean gamma power was significantly higher in NFB mice than in CTR mice (b = 0.010, SE = 0.002, t(4541) = 5.06, Holm-adjusted p < 0.001). In contrast, there were no significant between-group differences during baseline (b = −0.001, SE = 0.003, t(142) = −0.32, Holm-adjusted p = 1.00) and post-training (b = −0.001, SE = 0.002, t(142) = −0.36, Holm-adjusted p = 1.00). An inverse pattern was observed for beta activity. During target-hit trials, mean beta power was significantly lower in NFB mice than in CTR mice (b = −0.003, SE = 0.001, t(4541) = −3.52, Holm-adjusted p = 0.001). No significant between-group differences were found during baseline (b = 0.001, SE = 0.002, t(142) = 0.23, Holm-adjusted p = 1.00) and post-training (b = 0.000, SE = 0.002, t(142) = −0.08, Holm-adjusted p = 1.00). The findings support that gamma and beta power were both modulated before hit during NGP training.

We next examined the temporal dynamics of NGP modulation around target hits. Hit-aligned NGP time series showed a pronounced increase peaking in the pre-hit interval approximately from −500 to −300 ms in NFB mice relative to CTR mice (figure 5a). To characterize the spectral contributions underlying this pattern, we quantified the within-trial modulation depth of gamma and beta power, defined as the mean z-scored power in the peak modulation window (figure 5b, c, d). Compared with CTR mice, NFB mice exhibited significantly higher gamma modulation (b = 1.627, SE = 0.047, t(4541) = 34.49, p < 0.001) and lower beta modulation (b = −0.789, SE = 0.035, t(4541) = −22.43, p < 0.001).

**Figure 5.**
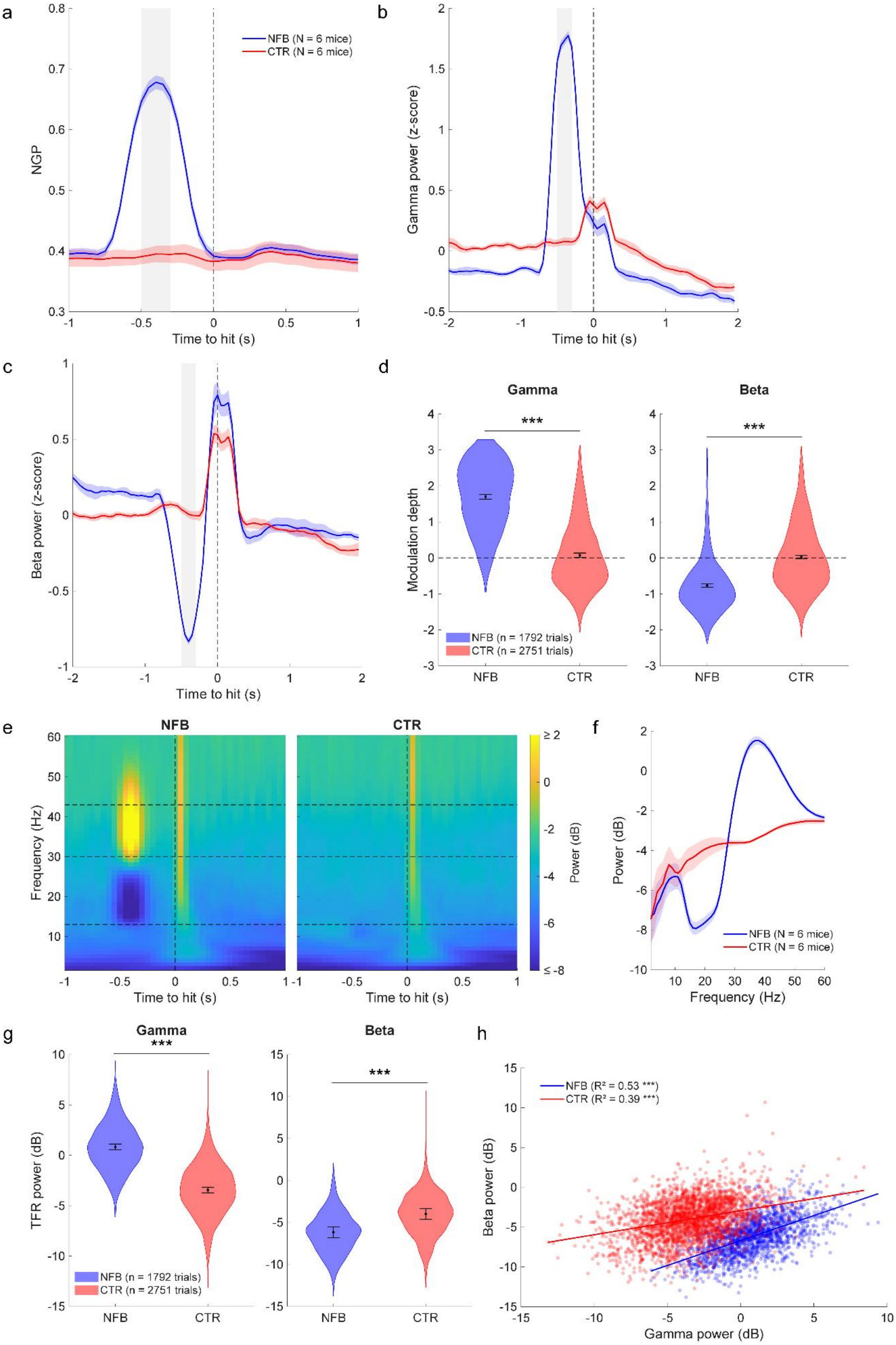
Oscillatory dynamics preceding target hits. (a) Time courses of NGP. (b) Z-scored gamma power (30–43 Hz). (c) Z-scored beta power (13–30 Hz). Colored lines and shaded areas represent group means and standard errors of the mean, respectively, in (a–c). Gray shading highlights the peak modulation window in the pre-hit interval (−500 to −300 ms). (d) Violin plots show the distributions of modulation depth (i.e., mean z-scored power in the pre-hit window). Dot symbols and error bars represent LMM-estimated means and 95% confidence intervals, respectively. Group effects estimated using LMMs: gamma band (b = 1.627, p < 0.001, adjusted R^2^ = 0.44); beta band (b = −0.789, p < 0.001, adjusted R^2^ = 0.18). (e) TFRs aligned to hit for the NFB and CTR groups. Power values were baseline-normalized to dB units. (f) The line plot illustrates the time-averaged power per frequency in the pre-hit interval for the NFB and CTR groups. Colored lines and shaded areas represent group means and standard errors of the mean, respectively. (g) Violin plots show the distributions of mean TFR power in the pre-hit interval. Dot symbols and error bars represent LMM-estimated means and 95% confidence intervals, respectively. Group effects estimated using LMMs: gamma band (b = 4.285, p < 0.001, adjusted R^2^ = 0.48); beta band (b = −2.183, p < 0.001, adjusted R^2^ = 0.39). (h) The scatterplot illustrates the association between gamma and beta power for the NFB and CTR groups. Filled dots represent individual trials, and colored lines represent LMM-estimated regressions. Gamma power was positively associated with beta power in both NFB (b = 0.627, p < 0.001, adjusted R^2^ = 0.53) and CTR (b = 0.303, p < 0.001, adjusted R^2^ = 0.39) groups. There was also a significant group difference in the gamma–beta association, with NFB mice showing a more positive relationship than CTR mice (b = 0.324, p < 0.001, adjusted R^2^ = 0.53). *p < 0.05, **p < 0.01, ***p < 0.001.

To further characterize the time-frequency dynamics in target-hit trials relative to the baseline, we compared baseline-normalized TFR between groups (figure 5e, g). Consistent with the analysis of modulation depth, NFB mice exhibited significantly higher mean gamma power in the pre-hit window than CTR mice (b = 4.285, SE = 0.199, t(4541) = 21.53, p < 0.001). Conversely, mean beta power was significantly lower in NFB mice than in CTR mice (b = −2.183, SE = 0.464, t(4541) = −4.70, p < 0.001). Moreover, while we observed positive associations between gamma and beta power (figure 5h) in NFB (b = 0.627, SE = 0.018, t(1790) = 33.98, p < 0.001) and CTR (b = 0.303, SE = 0.016, t(2749) = 19.27, p < 0.001) mice, NFB mice showed significantly stronger gamma–beta association than CTR mice (b = 0.324, SE = 0.026, t(4539) = 12.66, p < 0.001). Hence, these findings support the comodulation of gamma and beta power in NFB mice, consistent with the experimental contingency for successful control of NGP.

To assess the contributions of gamma and beta power to task performance in NFB mice, we first compared the gamma-only, beta-only, and both-combined GLMM models of trial outcomes as a function of baseline-corrected, log-transformed mean trial power. The both-combined model provided a significantly better fit than either the gamma-only model (likelihood-ratio test: χ²(2) = 361.18, p < 0.001) or beta-only model (χ²(2) = 256.66, p < 0.001). Consistent with the likelihood-ratio tests, the both-combined model exhibited the lowest Akaike Information Criterion (AIC: 4598.8) and Bayesian Information Criterion (BIC: 4648.3) compared with the gamma-only model (AIC: 4956.0, BIC: 4993.1) and beta-only model (AIC: 4851.5, BIC: 4888.6). These results indicated that gamma and beta activity jointly characterized trial-level variations associated with target attainment, consistent with the relative contributions of these bands to the NGP metric.

Hence, we finalized the GLMM model with group, both gamma and beta power, and session as predictors of hit probability (figure 6). The results showed that neither Group ×Session, Gamma × Session, Beta × Session, Group × Gamma × Session, nor Group × Beta × Session interaction was significant (ps > 0.18), indicating that the associations between oscillatory power and hit probability, as well as between-group differences in these associations, did not significantly vary across sessions. Meanwhile, session-averaged contrasts revealed significant between-group differences in the associations between gamma power and hit probability (b = 9.788, SE = 0.754, F(1, 7188) = 168.63, p < 0.001) and between beta power and hit probability (b = −4.366, SE = 0.594, F(1, 7188) = 54.02, p < 0.001). Specifically, higher gamma power was positively associated with the log odds of a target hit in NFB mice (b = 8.512, SE = 0.550, F(1, 7188) = 239.32, p < 0.001), whereas it was negatively associated with the log odds in CTR mice (b = −1.277, SE = 0.515, F(1, 7188) = 6.14, p = 0.013). Conversely, higher beta power was more negatively associated with the log odds of a target hit in NFB mice (b = −6.683, SE = 0.369, F(1, 7188) = 328.90, p < 0.001) than in CTR mice (b = −2.318, SE = 0.466, F(1, 7188) = 24.76, p < 0.001). In line with NGP modulation, gamma and beta activity were differentially associated with trial outcomes in NFB mice compared with CTR mice.

**Figure 6.**
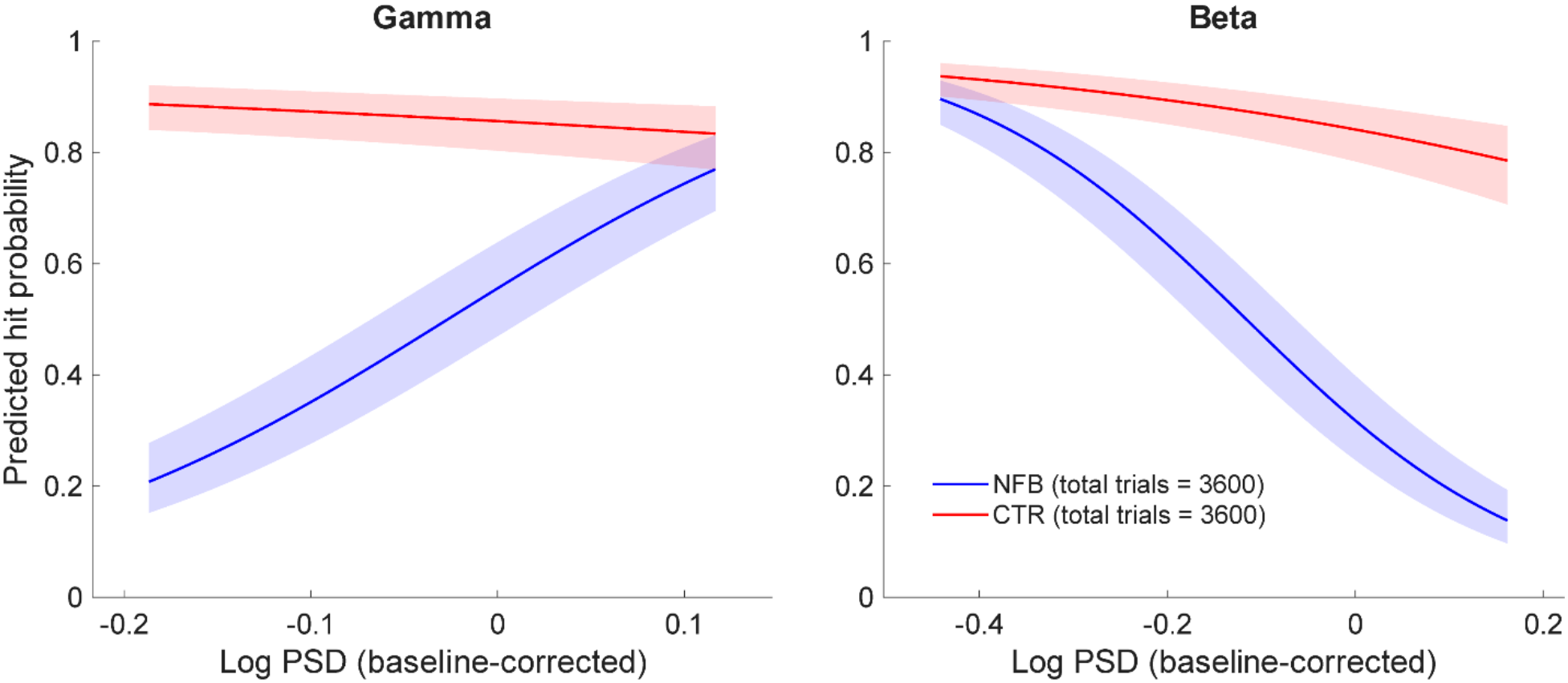
GLMM analysis of trial-level power and target-hit probability. Session-averaged associations between predicted hit probability and baseline-corrected, log-transformed gamma (30–43 Hz; left) and beta (13–30 Hz; right) power for the NFB and CTR groups. Predictions were obtained from a binomial GLMM with a logit link. Neither the Group ×Session, Gamma/Beta × Session, nor Group × Gamma/Beta × Session interactions reached statistical significance (ps > 0.18). Session-averaged differences between groups in the associations of the log odds of a target hit with gamma power (b = 9.788, p < 0.001) and beta power (b = −4.366, p < 0.001) were significant. Colored lines and shaded areas represent GLMM-estimated mean predicted probabilities and their 95% confidence intervals, respectively.

Together, these findings demonstrate that successful outcomes during NGP training were characterized by both increased gamma oscillations and decreased beta oscillations in the conditioned region. The observed spectral patterns were consistent with the selective reinforcement contingency by the closed-loop neurofeedback system.

### 3.3. Training-related changes in oscillatory activity

To determine whether oscillatory activity changed over the course of training, we evaluated between-group differences in gamma and beta power across the 12 sessions. We first examined changes in log-transformed baseline power (figure 7a). Neither gamma nor beta power exhibited a significant Group ×Session interaction (gamma: b = 0.003, SE = 0.003, t(140) = 1.12, p = 0.26; beta: b = 0.001, SE = 0.006, t(140) = 0.13, p = 0.90). Meanwhile, both groups showed significant increases in gamma power across sessions (NFB: b = 0.030, SE = 0.002, t(140) = 13.60, p < 0.001; CTR: b = 0.026, SE = 0.002, t(140) = 12.01, p < 0.001). Similarly, beta power increased across sessions in both groups (NFB: b = 0.025, SE = 0.005, t(140) = 5.45, p < 0.001; CTR: b = 0.024, SE = 0.005, t(140) = 5.27, p < 0.001).

**Figure 7.**
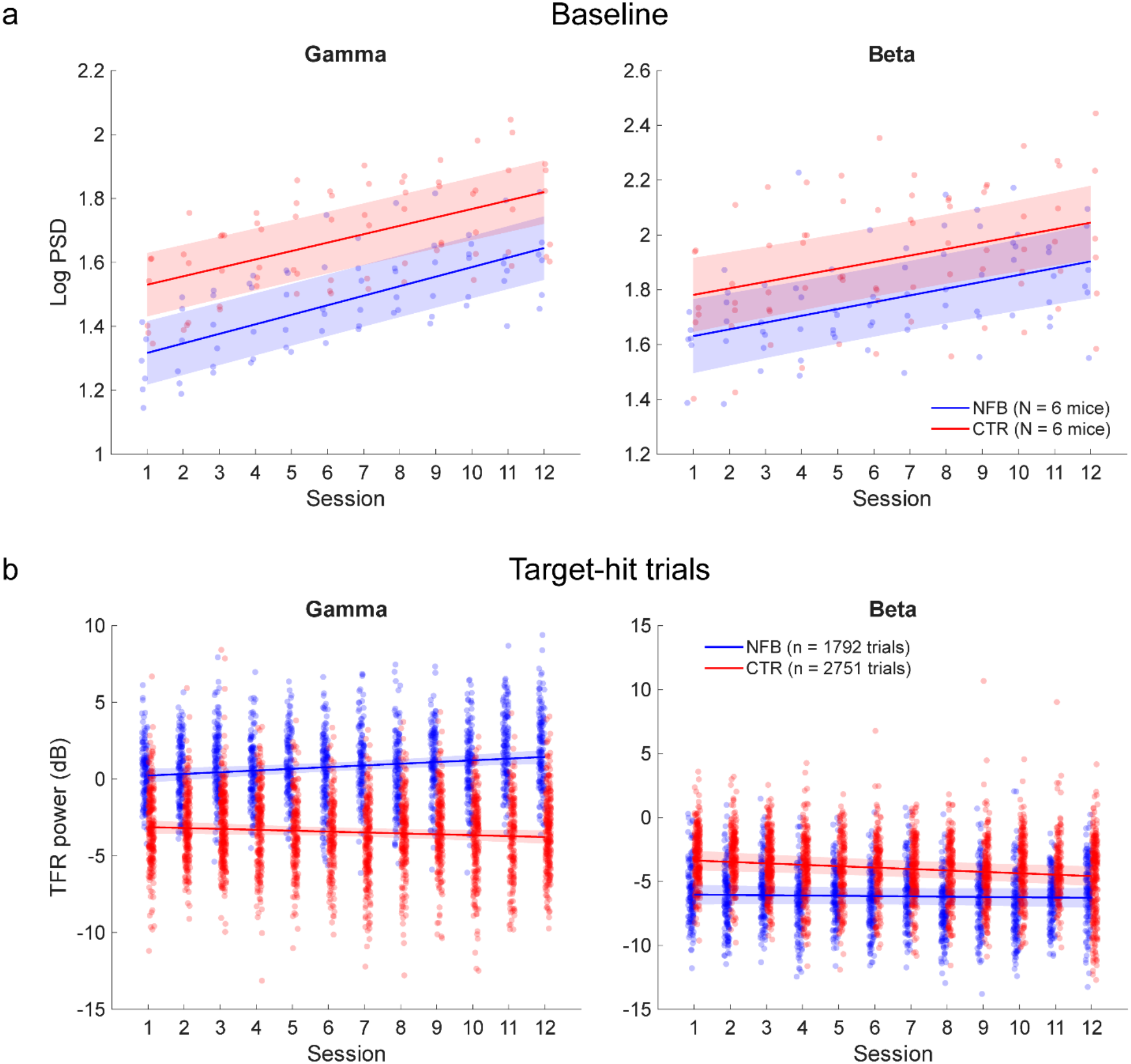
Training-related changes in oscillatory activity. (a) Log-transformed baseline gamma (30–43 Hz) and beta (13–30 Hz) power across sessions for the NFB and CTR groups. Group × Session interactions estimated using LMMs: gamma band (b = 0.003, p = 0.26, adjusted R^2^ = 0.89); beta band (b = 0.001, p = 0.90, adjusted R^2^ = 0.64). (b) Baseline-normalized TFR power (dB) in the pre-hit window (−500 to −300 ms) across sessions for the NFB and CTR groups. Group × Session interactions estimated using LMMs: gamma band (b = 0.169, p < 0.001, adjusted R^2^ = 0.48); beta band (b = 0.088, p = 0.11, adjusted R^2^ = 0.39). Filled dots represent individual animals in (a) and individual trials in (b). Colored lines and shaded areas represent LMM-estimated means and 95% confidence intervals, respectively.

We next examined whether baseline-normalized modulation in the pre-hit window changed over training (figure 7b). In contrast to baseline power, mean gamma TFR power exhibited a significant Group × Session interaction (b = 0.169, SE = 0.045, t(4539) = 3.76, p < 0.001). Specifically, mean gamma TFR power significantly increased across sessions in NFB mice (b = 0.111, SE = 0.032, t(4539) = 3.41, p < 0.001), whereas it did not significantly change in CTR mice (b = −0.059, SE = 0.031, t(4539) = −1.88, p = 0.060). In contrast, mean beta TFR power showed no significant Group ×Session interaction (b = 0.088, SE = 0.055, t(4539) = 1.59, p = 0.11).

These findings suggest that although the training might not induce selective changes in baseline oscillatory activity across sessions, related changes in task-dependent activity differed between groups. Specifically, the progressive increase in mean gamma TFR power in NFB mice, in conjunction with the analysis of maximal improvement and NGP threshold, supports that the training was associated with enhanced gamma modulation preceding target hits. In line with previous research (Lu et al., 2025), this pattern suggests that the efficacy of neurofeedback training may lie in facilitating task-dependent functional changes rather than sustained changes at the baseline level.

### 3.4. M1–DLS functional connectivity

Additionally, given previous research indicating the contribution of cortico-striatal circuits during conditioning of M1 (Koralek et al., 2012; Koralek et al., 2013), we conducted exploratory analyses on the potential M1–DLS interactions by measuring their functional connectivity with phase-based metrics (i.e., dwPLI and PSI) during target-hit trials (figure 8).

**Figure 8.**
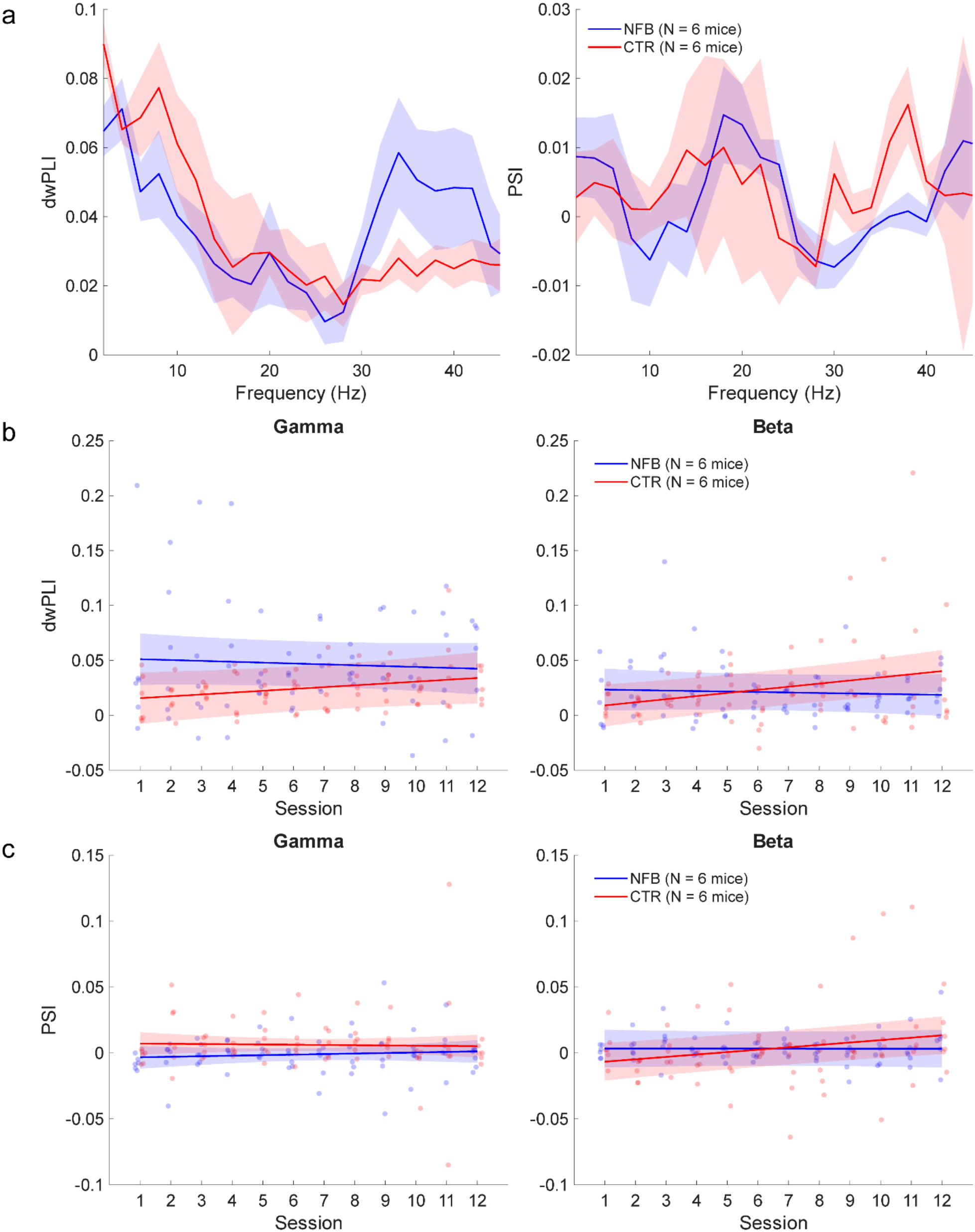
M1–DLS functional connectivity. (a) dwPLI (2–45 Hz; left) and PSI (2–45 Hz; right) during target-hit trials for the NFB and CTR groups. Colored lines and shaded areas represent group means and standard errors of the mean, respectively. (b) Gamma-band (30–43 Hz; left) and beta-band (13–30 Hz; right) dwPLI across sessions. LMM results for gamma band (adjusted R^2^ = 0.38): Group × Session interaction (b = −0.002, p = 0.098); session-averaged group difference (b = 0.022, p = 0.13). LMM results for beta band (adjusted R^2^ = 0.31): Group ×Session interaction (b = −0.003, p = 0.011); session-averaged group difference (b = −0.004, p = 0.76). (c) Gamma-band (left) and beta-band (right) PSI across sessions. LMM results for gamma band (adjusted R^2^ = 0.02): Group ×Session interaction (b = 0.001, p = 0.53); session-averaged group difference (b = −0.007, p = 0.029). LMM results for beta band (adjusted R^2^ = 0.45): Group ×Session interaction (b = −0.002, p = 0.019); session-averaged group difference (b = 0.000, p = 0.99). Filled dots represent individual animals in (b) and (c). Colored lines and shaded areas represent LMM-estimated means and 95% confidence intervals, respectively.

Descriptive results indicated that dwPLI^M1-DLS^ was higher in the gamma band in NFB mice relative to CTR mice. Nonetheless, gamma-band dwPLI ^M1-DLS^ showed no significant session-averaged group difference (b = 0.022, SE = 0.015, F(1, 140) = 2.27, p = 0.13) nor Group ×Session interaction (b = −0.002, SE = 0.001, t(140) = −1.67, p = 0.098). Although beta-band dwPLI^M1-DLS^ showed no session-averaged group difference (b = −0.004, SE = 0.012, F(1, 140) = 0.10, p = 0.76), there was a significant Group × Session interaction (b = −0.003, SE = 0.001, t(140) = −2.59, p = 0.011). Beta-band dwPLI^M1-DLS^ increased across sessions in CTR mice (b = 0.003, SE = 0.001, t(140) = 3.17, p = 0.002), but not in NFB mice (b = 0.000, SE = 0.001, t(140) = −0.49, p = 0.62).

Meanwhile, descriptive results indicated that PSI^M1-DLS^ was more negative in the gamma band in NFB mice compared with CTR mice, indicating M1 leads DLS. Gamma-band PSI showed a significant session-averaged group difference (b = −0.007, SE = 0.003, F(1, 140) = 4.89, p = 0.029), whereas there was no Group ×Session interaction (b = 0.001, SE = 0.001, t(140) = 0.62, p = 0.53). Similar to dwPLI, although beta-band PSI showed no significant session-averaged group difference (b = 0.000, SE = 0.009, F(1, 140) = 0.00, p = 0.99), the Group ×Session interaction was significant (b = −0.002, SE = 0.001, t(140) = −2.37, p = 0.019). Beta-band PSI became more positive across sessions in CTR mice (b = 0.002, SE = 0.001, t(140) = 3.34, p = 0.001), but not in NFB mice (b = 0.000, SE = 0.001, t(140) = −0.02, p = 0.99).

These exploratory findings suggest that NFB training showed no significant changes in functional connectivity between M1–DLS. Although only gamma-band PSI showed a reliable group difference, further phase-based investigations may help clarify whether task-dependent interactions occur within cortico-striatal circuits. However, the data do not exclude potential NFB-induced functional connectivity effects between M1 and other brain regions. Meanwhile, the findings should be taken with caution as not suggesting any causal relationships between the regions during neurofeedback training, which requires experimental manipulation and additional controls.

## 4. Discussion

In this study, we established a closed-loop LFP neurofeedback system for freely moving mice, enabling online auditory feedback and reinforcement contingent on NGP. By using relative spectral power as the reinforcer metric, the paradigm provides an experimental framework for investigating the differential modulation of two oscillatory components, which can be extended to multiple frequency components. In contrast to prior work using auditory feedback in rodents (Shi et al., 2024), this study combined NGP conditioning with adaptive thresholding and an active sham control condition. Our findings suggest that successful NGP modulation was associated with both increased gamma and decreased beta power, supporting the feasibility of using relative spectral power to investigate the volitional control of cortical oscillatory activity. Furthermore, simultaneous recordings from M1 and DLS allowed an exploration of inter-regional oscillatory dynamics during training.

### 4.1. Differential modulation through relative spectral power

Previous studies have established the feasibility of conditioning cortical oscillations through LFP neurofeedback in non-human primates (Engelhard et al., 2013; Khanna & Carmena, 2017; Chauvière & Singer, 2019). More recently, Shi et al. (2024) extended this approach to rodents using an auditory feedback paradigm (see also Koralek et al., 2012) that enabled head-fixed mice to increase low-gamma power in M1 or V1. The present study built on this work by adapting the training protocol for freely moving mice while introducing NGP as the control metric and adaptive thresholding during training.

A distinctive feature of the present paradigm lies in the adoption of NGP rather than absolute gamma power as the control signal. While previous research (Shi et al., 2024) focused on the volitional upregulation of absolute gamma power in mice, NGP represents gamma power relative to a broad frequency range encompassing both beta and gamma bands. Accordingly, successful NGP modulation may involve enhanced gamma power, suppressed beta power, or a combination of both. Our findings indicate that target attainment was associated with selective changes in both frequency bands, further supporting the potential of LFP neurofeedback for investigating the regulation of cortical oscillatory activity in mice.

Importantly, the present study not only extends the normalized-power-based approach (Lu et al., 2025) to mice using auditory feedback, but it also strengthens the practicality of designing control metrics that incorporate multiple frequency bands of interest in neurofeedback training. Although Lu et al. (2025) initially adopted normalized beta power to obtain a more stable control signal to represent changes in beta power, their findings revealed that the inclusion of gamma activity in the control metric contributed to target attainment depending on the particular targeted level of normalized beta power. By intentionally combining narrow-band gamma and beta activity in NGP, our study further supports the utility of relative spectral power in conditioning multiple oscillatory components during neurofeedback.

More broadly, relative spectral power provides an experimental framework for studying the dynamics and differential regulation of CNOs across frequency bands that are potentially subject to volitional modulation. Examining the conditions under which different oscillatory components can be modulated may have implications for understanding how functionally related oscillations are regulated (or altered in pathological conditions; see Hammond et al., 2007; Oswal et al., 2013). The present findings suggest that through NGP conditioning, it is possible to modulate gamma and beta activity in opposite directions. Given the complementary roles of these oscillations in cognitive and sensorimotor processes (e.g., Guerra et al., 2022; Jiang et al., 2024; Lundqvist et al., 2016; Lundqvist et al., 2018; Omelyusik et al., 2026; Zhao et al., 2025), their differential modulation may help elucidate the underlying regulatory mechanisms.

### 4.2. Potential applications in research

One vital application of the present paradigm is the investigation of neural mechanisms underlying neurofeedback (or neuroprosthetic) learning. Previous research has demonstrated that the conditioning of M1 activity may involve broader cortico-striatal networks (Koralek et al., 2012; Luo et al., 2024; Neely et al., 2018), suggesting that volitional modulation of cortical activity may depend on coordinated activity across interconnected brain regions. The present findings indicate selective changes in both gamma and beta oscillations associated with task performance, providing an additional dimension for circuit-level investigations of neurofeedback learning. Although the observed gamma-band PSI remains exploratory and does not establish direct M1–DLS interactions in association with successful NGP modulation, it encourages more research on inter-regional oscillatory dynamics through relative-power-based neurofeedback. This approach may help clarify how functional connectivity across neural circuits evolves during neurofeedback and whether these changes contribute to the acquisition and maintenance of cortical regulation (Derosier et al., 2021; Engel et al., 2013; Liu & Schieber, 2020).

Furthermore, neurofeedback training based on relative spectral power may provide a useful paradigm for translational research targeting pathology-related oscillatory activity (Mathalon & Sohal, 2015; Ros et al., 2014). For instance, motor deficits in Parkinson’s disease (PD) have been associated with exaggerated beta oscillations in cortico-basal ganglia networks (Brittain & Brown, 2014; Little & Brown, 2014; Radcliffe et al., 2023), whereas gamma activity has been associated with prokinetic processes (Jenkinson & Brown, 2011; Litvak et al., 2012; Ulloa, 2022). Given the potentially complementary contributions of these oscillations to motor functioning, the present paradigm may be adapted to investigate whether NGP conditioning can facilitate differential modulation of gamma and beta activity in mouse models of PD and whether such changes in targeted activity are accompanied by improvements in motor performance. Combined with behavioral assessments and circuit-specific manipulations (Cui et al., 2024; Kondabolu et al., 2016), similar approaches may help elucidate the functional outcomes of differential oscillatory modulation and inform future neurofeedback-based interventions (Bichsel et al., 2021; He et al., 2020; Rouzitalab et al., 2023).

### 4.3. Limitations and future directions

Several limitations of the present study should be acknowledged. First, we primarily examined changes in oscillatory activity without systematically investigating their behavioral correlates (see Karvat et al., 2020; Khanna & Carmena, 2017). By the same token, although artifact-control procedures were implemented, the influence of overt behavior on the control signal might not be completely excluded. Furthermore, behavioral assessments were not conducted before and after neurofeedback training, leaving the behavioral outcomes of oscillatory modulation unclear. In addition, whether neurofeedback training may induce sustained changes in targeted activity remains unclear. While we observed progressive increases in pre-hit gamma power in NFB mice relative to controls, there were no reliable between-group differences in baseline power across sessions (see also Lu et al., 2025). Nonetheless, the lack of selective changes in resting-state periods does not necessarily exclude the possibility of training-related effects (Engelbregt et al., 2016; Rance et al., 2018). Future studies incorporating motion tracking, behavioral assessments, and longitudinal comparisons may help characterize the behavioral profiles of task-dependent changes in neurofeedback and potential sustained changes in neural activity.

Moreover, since the neural mechanisms underlying the acquisition and maintenance of volitional control remain incompletely understood (Galang et al., 2025), one promising direction is to investigate neurofeedback learning from the perspective of neural manifolds, which describe the low-dimensional structure constraining neural population dynamics (Gallego et al., 2017; Langdon et al., 2023; Perich et al., 2025; Sadtler et al., 2014). As LFPs reflect aspects of coordinated population activity (Buzsáki et al., 2012; Einevoll et al., 2013; Friston et al., 2015), combining LFP neurofeedback with manifold-based analyses may help characterize the endogenous regulation of neural dynamics (Athalye et al., 2017; Esparza et al., 2023; Gallego-Carracedo et al., 2022). Future investigations can examine how different control metrics of relative spectral power may affect the learning of volitional modulation and how training-related changes may depend on functional connectivity across brain regions, and whether progress in neurofeedback learning is associated with changes in neural manifolds. Additionally, combining these approaches with cell-type-specific manipulation may help identify the cellular and circuit mechanisms that contribute to neurofeedback learning (Cardin et al., 2009; Chen et al., 2017; Luo et al., 2026).

In summary, the present work extends previous LFP neurofeedback paradigms in rodents (Koralek et al., 2012; Shi et al., 2024) and provides a flexible experimental framework for investigating differential comodulation of narrow-band cortical oscillations and associated inter-regional dynamics. Extending this approach to population-level and circuit-specific investigations may advance our understanding of the neural mechanisms underlying neurofeedback learning and inform future translational research.

## Acknowledgments

We appreciate helps from members of the Ni group and the Chen group at Fudan University.

## Data availability statement

The datasets used and/or analyzed during the current study are available from the corresponding author upon request. At the time of publication, customed codes are available at: https://github.com/NiLab-FDU/

## Ethics statement

All animal procedures were approved by Animal Care and Use Committee at Fudan University Shanghai Medical College (Protocol number: DS-2021-165).

## Author contributions

Project Design: J.Ni, S.K. Choi, and L.Chen; Manuscript writing: S.K. Choi and J.Ni; Software implementation: S.K.Choi; Data analysis: S.K. Choi, J.Ni; Animal experiments: S.K.Choi; Project supervise and founding: J.Ni and L.Chen;

## Supplementary Materials

**Figure S1.**
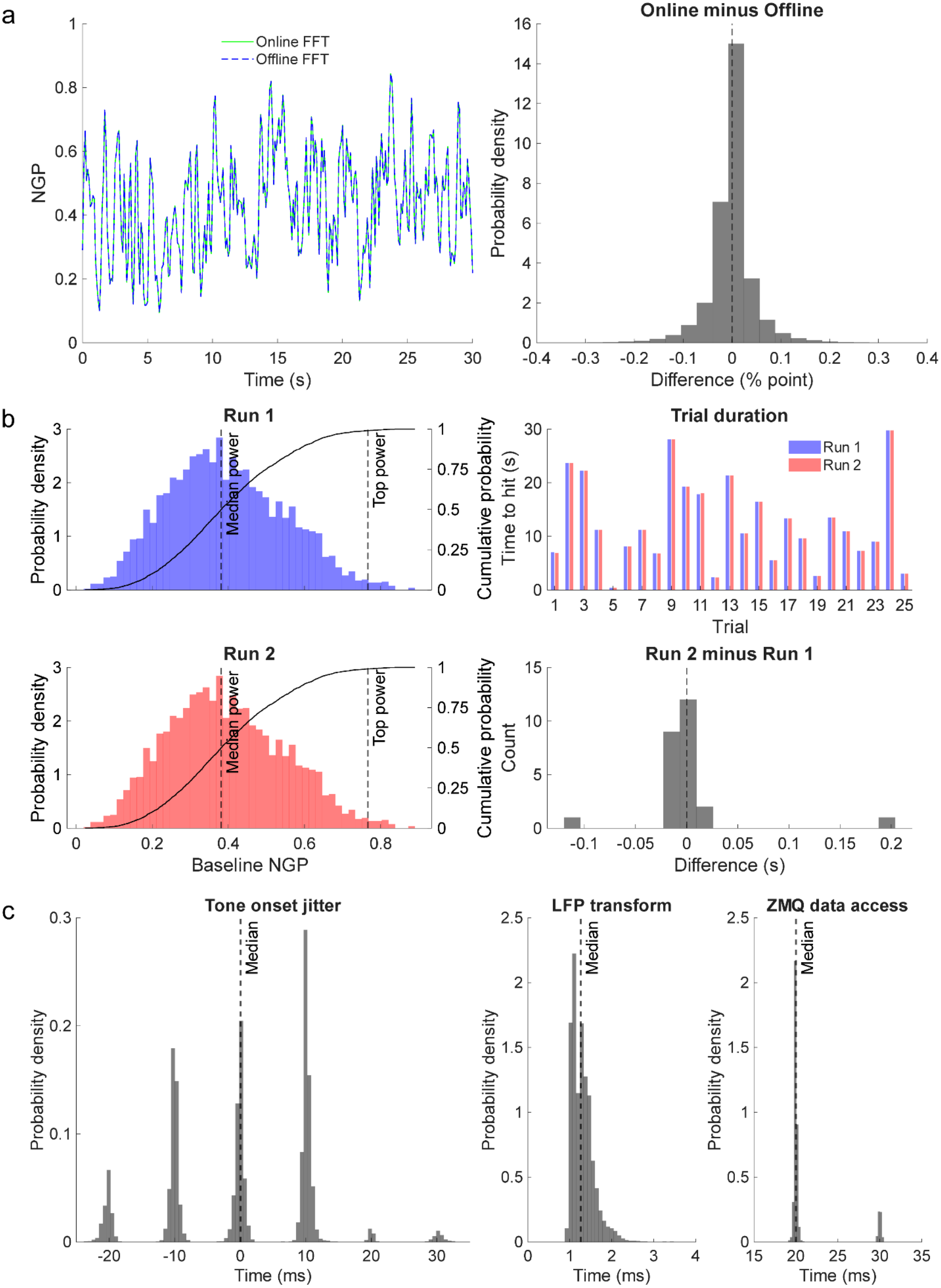
Validation of the real-time neurofeedback system. (a) Comparison of online and offline computation based on the same signal processing pipeline. Left: example NGP time series. Right: distribution of differences between online and offline computations throughout an example session (∼35 min). The two time series showed close agreement, with minimal discrepancies between online and offline estimates (mean bias = −1.759 × 10^−5^, RMSE = 5.399 × 10^−4^, MAE = 2.924 ×10^−4^). These results indicate that the online FFT-based spectral estimation algorithm closely matched the offline calculation. (b) Comparison of two pseudo-online runs of the same pre-recorded LFP data replayed through Open Ephys. Left: baseline NGP distribution for Run 1 (top) and Run 2 (bottom). Right: trial durations for all successful trials in the two runs (top) and the corresponding differences in trial duration between the runs (bottom). The two runs produced identical baseline NGP distributions. When initialized with the same parameters (i.e., median and top power), both runs yielded identical numbers of target hits, with closely matching trial durations. These results demonstrate the reproducibility of baseline estimation and target detection given identical input data. (c) Descriptive statistics of temporal performance. Left: deviations of tone-onset intervals during online feedback from the nominal 100-ms updating interval over a session. Center: processing time of the LFP transform algorithm measured throughout a session. Right: intervals between data-packet arrivals over data-access loops, measured independently without signal processing. Across a representative session, the mean deviation was approximately 0.02 ms (SD = 10.99 ms). The FFT-based NGP computation was executed rapidly (median = 1.26 ms [1.08–1.43 ms]), whereas data acquisition loops were more time-consuming (median = 20.01 ms [19.92–20.14 ms]). Overall, these measurements support the system’s capacity to perform online spectral estimation and deliver auditory feedback within reasonable processing time.

